# Microbiome variation in European insectivorous bats is shaped by host identity and seasonal diet shifts, not by co-roosting

**DOI:** 10.64898/2026.12.14.774077

**Authors:** Chloé Vescera, Pauline van Leeuwen, Cécile Van Vyve, Quentin Smits, Johan Michaux

## Abstract

Understanding how insectivorous bats adjust their diet and gut microbiome during the breeding season is crucial to evaluating their adaptability to reproductive demands and environmental change. We examined this diet-microbiome interplay in two European bat species, *Myotis emarginatus* and *Rhinolophus ferrumequinum*, in Wallonia, Belgium. Using DNA metabarcoding of both prey (COI) and bacterial communities (16S rRNA) from more than 300 guano samples collected across June, July and August, we found that host species identity was the strongest predictor of microbiome composition, indicating species-specific bacterial community structures. Roost composition, defined by whether each bat roost hosted either single- or mixed-species groups, did not influence gut microbiota richness and composition. *M. emarginatus* exhibited higher microbiome alpha-diversity and prey richness than *R. ferrumequinum*. In both species, prey richness peaked in June, whereas microbiome richness was lower at that period, suggesting that bacterial diversity did not track dietary breadth. Seasonality significantly structured microbiome composition in both species, but with distinct patterns: in *M. emarginatus*, June samples were clearly separated from those of July and August, in parallel with a marked seasonal dietary shift, whereas in R. ferrumequinum, July stood out more strongly. Colony counts showed that *M. emarginatus* gave birth earlier than *R. ferrumequinum*, and in each species the main microbiome shift coincided with the onset of births. Although mixed-species roosting influenced microbiome composition, its effect remained limited compared with host identity, and colony size explained very little variation overall. Finally, diet and microbiome were significantly associated at fine taxonomic resolution, especially in *M. emarginatus*. Overall, this study shows that the guano microbiome of insectivorous bats is shaped by a complex interplay between host identity and seasonal diet shifts.

## INTRODUCTION

Compared to non-flying mammals, bats have shorter gut and transit time and support a lower microbial biomass, similar to birds (Price et al., 2015; Klite, 1965). Flight would impose morphological and physiological constraints on hosts, hence favoring low body mass (Price et al., 2015; Caviedes-Vidal et al., 2007), while being associated with the drawback that less time is allocated to nutrient uptake (Jones et al., 2022). In addition, bats are generally incredibly long-lived relative to their size (Podlutsky et al., 2005). As major reservoirs of various harmful microorganisms (Dimkić et al., 2021; Federici et al., 2022) and positioned at key roles in ecosystems (i.e. pest control, trophic link, nutrient cycling; Kasso & Balakrishnan, 2013), studying the bat gut microbiome is thus relevant to improve our understanding of bats’ role in future potential emerging zoonoses and resilience across changing climatic and anthropogenic conditions.

Microbiome, or bacterial communities in this context, are complex and dynamic and they can influence the host behavior, energetics, nutrition and health (Fontaine et al., 2018; Kohl, 2012; Vuong et al., 2017). Notably, in mammals, bacteria can promote energy extraction from various food sources by synthesizing degrading enzymes which may not be encoded by the host genome (Mackie, 2002). In turn, host diet (Corduneanu et al., 2023; Popov et al., 2023; Gu et al., 2024; Ingala et al., 2019; Carrillo-Araujo et al., 2015), age (Dietrich et al., 2018), sex (Dietrich et al., 2018), physiology (e.g. reproductive status (Dietrich et al., 2018; Phillips et al., 2012; Russo & Ancillotto, 2015; Kervyn et al., 2022)), genetics (phylogeny; (Ingala et al., 2021; Ingala et al., 2018; Carrillo-Araujo et al., 2015)), and external stimuli such as social factors (e.g. colony size), seasonality (Dietrich et al., 2018; Gu et al., 2024; Xiao G. et al., 2019), geography (Kolodny et al., 2019; Mohd-Yusof et al., 2022; Luo et al. 2026), and environmental conditions (Lutz et al., 2019; Xiao Y. et al., 2019) all drive changes in bat gut microbiome. That many impacting variables render the study of the microbiome difficult, especially in natural systems.

Depending on the bat studied species, various variables have been described as the most influential predictors of gut microbial diversity, structure, composition and function. First, the gut microbiome undoubtedly greatly varies among bat individuals (Banskar et al., 2016; Dietrich et al., 2017; Ingala et al., 2021; Presley et al., 2021). Many species of bacteria can ensure analogous functions in the gut ⎯ a pattern termed “functional redundancy”, and bacteria would be mostly selected for the function they fulfill rather than by their taxonomy, potentially explaining these inter-individual variations (Ingala et al., 2021). The host species identity is also frequently described as a major predictor governing gut microbiome (e.g. (Gerbáčová et al., 2020; Corduneanu et al., 2023; Xiao Y. et al., 2019; Ingala et al., 2021; Lutz et al., 2019; Luo et al. 2026), with Lutz et al. suggesting that the influence of bat phylogeny on microbiome was due to congruence in hosts ecological features rather than in evolution (Lutz et al., 2019). Diet is a predominant ecological feature in humans as well as in other animals and it is considered as a key factor defining the gut microbiome (Ley et al., 2008; Muegge et al., 2011; David et al., 2014). Indeed, convergent diets frequently lead to convergent microbiomes across various mammalian host species (Huang et al., 2021; Muegge et al., 2011; Fujimura et al., 2010; Delsuc et al., 2014). In captive insectivorous bats of distinct species, microbiome communities and functions quickly converged following a diet uniformization (Xiao Y. et al., 2019). In fact, food composition would promote the abundance of selected resident bacterial taxa within the host gut, but transient bacteria can also be carried from the food items to the digestive tract and later excreted (Gu et al., 2024; Wu et al., 2011). Concurrently, the pool of gut bacteria likely determines which food items will be effectively digested (Ingala et al., 2021; Fontaine et al., 2018). However, most of the studies investigating the role of diet on the microbiome of free ranging bat individuals compared dietary guilds, and remained at categorical and broad-scale delimitations (Corduneanu et al., 2023; Ingala et al., 2021; Popov et al., 2023; Presley et al., 2021; Gu et al., 2024; Iyer et al. 2025). Additionally, previous works on several vertebrates’ taxa, including lizards (Holmes et al., 2019), birds (Schmiedová et al., 2022) and mammals (Teng et al., 2022; Li et al., 2016) highlighted that gut microbiome was finely tuned by food composition. Here we therefore assessed how a finely detailed diet (retrieved from a prior study (Vescera et al., 2024)) shaped the microbiome composition and structure of two European insectivorous bat species, *Myotis emarginatus* and *Rhinolophus ferrumequinum* (hereafter abbreviated as “ME” and “RF”, respectively). These two species belong to phylogenetically distant bat families within different suborders among Chiroptera (Vespertilionidae and Rhinolophidae families) (Hao et al., 2024) and present morphological differences, which are mostly related to echolocation (Arthur & Lemaire, 2021). Even though both species are insectivorous, they differ in their ecology, notably in their diet, hunting strategies and habitat use (Arthur & Lemaire, 2021; Alberdi et al., 2020; Galan et al., 2018), which might constrain microbiomes differently.

The breeding season adds a second source of microbiome variation, within each species. Reproduction may affect the gut microbiome in two ways. First, it acts directly on female physiology. Pregnancy and lactation sharply increase energy needs (Kurta et al., 1989), and reproductive females harbour a distinct microbiome compared with non-reproductive females, juveniles and males (Gaona et al., 2019). Second, it acts indirectly through diet. To meet these changing needs, females may adjust their dietary niche across reproductive stages (Gaona et al., 2019), while the prey available to them also changes with arthropod phenology. Reproductive state and seasonal diet changes are therefore expected to act together on the microbiome, and they are difficult to decouple in wild bats.

The breeding season also brings bats into close contact. Maternity colonies are associated with higher stress levels, frequent physical contact and possible immunological trade-offs (Klose et al., 2006; Christe et al., 2000; Dietrich et al., 2015), which may facilitate pathogen infection and transfer (Dietrich et al., 2015; Drexler et al., 2011). Indeed, pulses of infection during the reproductive period, together with host aggregation, drive many host–pathogen dynamics (Altizer et al., 2006; Dietrich et al., 2015; Hoarau et al., 2023). Similarly, physical proximity in multi-species bat aggregates could promote bacterial transfer between species (Corduneanu et al., 2023; Dietrich et al., 2018; Xiao Y. et al., 2019), as observed for viruses (Pons-Salort et al., 2014; Willoughby et al., 2017; Leopardi et al., 2018; Tan et al., 2020). ME and RF are ideal candidates to test this hypothesis, as they frequently share the same maternity roosts, where cross-species contacts are common across their range (Arthur & Lemaire, 2021; Flaquer et al., 2008; Dietz et al., 2013).

Clarifying the diet-microbiome-reproduction interconnection within gregarious insectivorous bat hosts allows to better understand how bats cope with the reproduction-related physiological challenges. Here, we explored the bacterial diversity, structure and composition of guano samples collected from ME and RF (species factor) in eight colonies hosting either one or both species (roost composition factor) and differing in number of individuals (colony size factor) during three months of their breeding season (temporal/reproductive factor). Finally, we assessed to which extent food items (diet factor) and bacterial taxa were connected.

More specifically, we first hypothesized that the microbiome would differ between species (1). We further expected bacterial transfers to occur between ME and RF living in the same roost, so that their fecal microbiomes show more similarities as compared to those of their conspecifics from single-species roosts (2). Thirdly, we hypothesized that the microbiome would vary throughout the breeding season (3), presumably because food opportunities change (arthropod phenology) and because females go through several breeding stages (pregnancy, parturition and lactation) and juveniles progressively join the colonies. Then we postulated that greater colony size would result in a more diversified microbiome (4). Lastly, we expected the diet and the microbiome to be tightly connected (5).

## MATERIAL AND METHODS

### Study sites and guano collection

During the 2021 breeding season, we sampled eight breeding colonies of either or both ME and RF in Wallonia, Belgium. Both species occur at the northern margin of their range in Wallonia. While the Aulne, Aubel and Rochefort maternity colonies were monospecific for ME, the Fraipont colony was monospecific for RF, and those from Borlon, Durbuy, Freyr, and Orval hosted both ME and RF (Fig. S1). Each maternity roost was visited three times (June, July and August) at a four-week interval (Table S1). The sampling period encompassed distinct female breeding states. At each visit, adults and juveniles of each species were counted visually (Table S1). ME pups, hairless and generally wrapped in their mother’s wings during their first days, were recorded as present but could not be counted reliably. No ME juveniles were observed in June. In ME, newborn pups were first seen on the 29^th^ of June and were present in most ME colonies during the July session. In contrast, RF juveniles were absent or rare in July (0–26% of RF individuals, depending on roost and visit date) and present in all RF colonies in August. In 2021, births therefore occurred earlier in ME than in RF, contrary to what is commonly observed (Arthur & Lemaire, 2021). As nursing lasts about four weeks in these species (Arthur & Lemaire, 2021; Richarz et al., 1989), it mostly occurred in July and eventually in early August depending on the roost. The samples consisted of fresh guano collected from plastic boxes that had been carefully cleaned (bleached 30%) and placed under the breeding colony for one night. We treated each individual fecal pellet as a distinct sample. In addition, at each roost visit, we placed two pieces of sterilized absorbent paper (Ahlstrom-Munksjö LabSorb™, Helsinki, Finland) in the boxes to serve as field controls in order to control for environmental contamination. Guano samples were stored in pure ethanol at -20°C within 12 hours of collection until DNA extraction.

### DNA extraction, PCR amplification and sequencing

We extracted DNA from 378 samples and 48 field controls using a QIAamp® Fast DNA Stool Mini Kit (Qiagen, Hilden, Germany), according to the manufacturer’s protocol for Isolation of DNA from Stool for Pathogen Detection, with some modifications. An extraction control was added to each extraction batch. We conducted a two-step PCR strategy with two replicates in the same way as (Vescera et al., 2024). Briefly, In PCR₁, we amplified the V3-V4 hypervariable regions of bacterial 16SrRNA genes using the S-D-Bact-0341-b-S-17 forward primer and the S-D-Bact-0785-a-A-21 reverse primer (Klindworth et al., 2013). PCR₁ negative and positive controls were included in every 96-well plate reaction to filter cross-contaminations and confirm taxonomic assignments. Positive controls consisted in a mock community (HM-783D: BEI Resources, U.S.) composed of genomic DNA from 20 bacterial strains at known concentrations. In the PCR₂, we incorporated Illumina tags using the Nextera XT index kit (Illumina, San Diego, CA). Following DNA purification, quantification and pooling at equimolarity, DNA library construction and sequencing were conducted at the University of Liège GIGA Genomics platform. Finally, for each replicate, a total of 378 samples, 48 field controls, 41 extraction controls, 5 PCR₁ negative controls and 5 PCR₁ positive controls were sequenced on an Illumina NovaSeq flow cell.

### Sequence data processing

We controlled the quality of demultiplexed reads with the FastQC software (Andrews, 2010). We then used Cutadapt (Martin, 2011) to remove all reads shorter than 180 bp and longer than 250 bp. Trimmed data was imported into QIIME 2 (v2021.8.0 (Bolyen et al., 2019)), where paired-end sequences were denoised, dereplicated into ASVs (Amplicon Sequence Variant) and chimeras were removed using the *dada2* plugin (Callahan et al., 2016). For taxonomic assignment, we used the SILVA full-length reference database (version 138.1 (Quast et al., 2013)) pre-formatted in QIIME 2 environment and clustered at 99% similarity (Robeson et al., 2020). After having trained this database into a scikit-learn Naive Bayes classifier specific to our primer, we used this classifier to assign the taxonomy of ASVs in QIIME 2. Following taxonomy assignment, we excluded all nonbacterial ASVs, those assigned to chloroplast or mitochondria, and those not defined at least to the class level. In addition, we only retained ASVs whose assignment confidence was ≥ 0.98. A phylogenetic tree was constructed using the *phylogeny* plugin based on MFFT alignment and FastTree (Bolyen et al., 2019). We imported the resulting files into the R statistical environment (v4.2.0 (R Core Team, 2022)) to build a *phyloseq* object (McMurdie & Holmes, 2013). We minimized the risk of obtaining false-positives and contaminations by removing all ASVs identified as contaminants using the *decontam* package (Davis et al., 2018). Then for each sample, we merged the bacterial taxa detected in both replicates (Schmiedová et al., 2022; Pafčo et al., 2018). Finally, we limited the variation in sequencing depth by rarefying the ASV feature table to 10,000 reads/sample, i.e. a sampling depth retaining ≥ 90% of samples. The final dataset was composed of 343 samples (192 ME and 151 RF) and 3,574 ASVs.

### Statistical analyses

We considered the impact of three discrete variables and a continuous variable on the microbiome diversity, structure and composition: (1) the species, which distinguished ME from RF; (2) the session, representing the three sampling months (June, July and August) throughout the breeding season; (3) the roost composition, which described whether ME and RF shared a roost (mixed colonies) or not (single colonies); and (4) the colony size. The four roost composition categories are hereafter referred to as “MEs”, “MEm”, “RFs” and “RFm” (“s” standing for “single” and “m” for “mixed”). We also accounted for the sampling locality (i.e. the maternity roost, eight levels), which was included as a random effect in the alpha-diversity models and examined visually in the beta-diversity analyses. Finally, we explored the influence of a multidimensional variable, the diet (5), on each species microbiome composition and structure.

We calculated three alpha-diversity metrics with the *phyloseq* package (McMurdie & Holmes, 2013): the Observed number of ASVs, Shannon’s diversity index and Faith’s Phylogenetic Diversity (FPD). We ran generalized linear mixed models to test whether each alpha-diversity index differed among samples and tested the impact of the species, session, roost composition and colony size within the *lme4* package (Bates et al., 2015). More specifically, we used the *glmer* function (GLMM) with a Gamma family for the Observed number of ASVs and the FPD and the *lmer* function (LMM) for the Shannon index. Depending on the model, session and/or locality were included as random effects to account for repeated sampling of the same roosts and months. The species × session models included locality as a random effect. The roost composition models included both session and locality, except for the Observed number of ASVs, for which only session was retained because the model did not converge with both. The colony size and species-only models included session as a random effect. When assessing a single fixed effect, pairwise comparisons were computed with Tukey post-hoc tests using the *glht* function from the *multcomp* package (Hothorn et al., 2023). When assessing multiple fixed effects, we used the pairwise contrasts of the least-squares means method within the *emmeans* package (Lenth et al., 2024; Searle et al., 1980).

To visualize the structural variation in microbial communities across samples, we performed principal-coordinate analysis (PCoA) using weighted and unweighted UniFrac distance matrices. We tested for significant differences in beta-diversity between species in interaction with sampling sessions, roost composition status of the colony and colony size using permutational multivariate analysis of variance (PERMANOVA) based on 9,999 permutations implemented in the *vegan* package (Oksanen et al., 2022). Alongside PERMANOVA, we conducted permutational analysis of multivariate dispersions (PERMDISP) based on 9,999 permutations to test the group variances homogeneity with the *betadisper* function in the *vegan* package (Oksanen et al., 2022). We then performed pairwise PERMANOVA to distinguish variations between groups with 9,999 permutations using the *pairwiseAdonis* package (Martinez Arbizu, 2020), with Benjamini and Hochberg corrected p-values. Additionally, we ran supervised learning classifiers to predict sample group membership (for each variable) based on unrarefied microbial communities at the ASV level, using the *sample-classifier* plugin (Bolyen et al., 2019). Specifically, we selected the random forest classifier for sample prediction and 70% of the input samples served to train the classifier.

### Diet - Microbiome relationship data generation and analysis

We used the dataset from (Vescera et al., 2024) for the diet of ME that corresponds to the same samples extracted for microbiome data generation. The diet of RF was generated in a similar way. Briefly, we amplified the mitochondrial cytochrome c oxidase subunit I (COI) using two primer pairs. We chose both the 133 bp fragment by Galan et al. (Galan et al., 2018; Gillet et al., 2015) and the 157 bp minibarcode described by Zeale et al. (Zeale et al. 2011). These primers are hereafter referred to as “Galan” and “Zeale”. For each primer pair, a total of 292 samples, 36 field controls, 31 extraction controls and 7 PCR_1_ controls were sequenced on an Illumina NovaSeq flow cell using 150 bp paired-end chemistry, a ≥ 5% PhiX control spike-in and targeting 100,000 reads per sample. Trimmed sequence data was imported into QIIME 2 (v2021.8.0 (Bolyen et al., 2019)), where paired-end sequences were denoised, dereplicated into ASVs (Amplicon Sequence Variant) and chimeras were removed using the *dada2* plugin. A custom BOLD database was curated using the method described by O’Rourke with some modifications (O’Rourke, 2020) and imported into the QIIME 2 environment to be trained against each Galan’s and Zeale’s sequences (outputs of *dada2*) with the fit-classifier-naive-bayes method from the *feature-classifier* plugin (Bokulich et al., 2018), generating two distinct scikit-learn Naive Bayes classifiers. Then, the taxonomy of the ASVs was assigned using the trained classifiers with the *classify-sklearn* method. ASVs assigned to the same taxa and at the same taxonomic level were pooled. Since the Galan primers detect Chordata DNA, it allowed us to identify the samples originating from RF and ME in mixed roosts. Whenever we could not confirm the presence of a taxonomic assignment within a 500 km radius around the study area, it was manually trimmed from the whole dataset. The remaining potential secondary predation or coprophagous taxa were kept in the dataset. Following the whole filtering process, our RF dataset consisted of 305 distinct biological entities (ASVs) across 90 samples, while the ME dataset comprised 509 ASVs within 195 samples.

Based on this dataset, we assessed prey abundance in feces, by calculating the weighted percentage of occurrence (wPO) for each sample, which is a semi-quantitative index (Andriollo et al., 2021; Deagle et al., 2019). We drew accumulation curves based on sample richness, which corresponds to q = 0 for Hill numbers. We considered the diversity curves to be significantly different if the 95% confidence intervals, built with 500 bootstraps, did not overlap. We then tested whether the average prey richness among samples differed between sessions at the arthropod order level by running generalized linear mixed models (GLMMs) with a quasi-Poisson error distribution. For each arthropod order tested, the response variable was the number of taxa identified in each sample. We fitted a model for each taxon order counting at least 20 prey taxa occurrences across all samples. Session was the fixed factor, while locality (i.e. the maternity roost) was introduced as a random factor to account for additional sources of variability in diet composition attributed to breeding site membership.

Additionally, to estimate diet composition variation, we retrieved PERMANOVA and PERMDISP outputs on ME diet from (Vescera et al., 2024). We conducted similar beta-diversity analysis for RF diet using non-metric multidimensional scaling (NMDS), based on a Horn-Morisita dissimilarity matrix of wPO data, using the *metaMDS* function. PERMDISP and PERMANOVA tests were conducted at the species and order level with sampling month as fixed variables.

To evaluate the strength of the microbiome-diet link, we finally performed Procrustes rotations (Gower, 1975) between ordination matrices for the 183 ME and 81 RF for which we gathered both microbial and dietary data (Vescera et al., 2024). As ordination matrices, we constructed non-metric multidimensional scaling (NMDS) based on a Horn-Morisita dissimilarity matrix. To evaluate whether the strength of the rotation (i.e. the correlation) differed according to the considered taxonomic level, we built diet- and microbiome-based NMDS ordinations, each summarized at taxonomic levels ranging from the finest (ASV) to the broadest (order). We then rotated the resulting NMDS ordinations in a pairwise fashion. The *protest* function (Oksanen et al., 2022; Peres-Neto & Jackson, 2001; Mardia et al., 1979) attested the significance between the rotation of two configurations through 1,000 permutations. We also aimed at pinpointing whether some bacterial taxa were associated with specific diet items. To do so, we fitted scalable joint species distribution models (sjSDMs; (Pichler & Hartig, 2021)) for each species separately and then visualized the model coefficients with heatmaps from the *ComplexHeatmap* package (Gu et al., 2016; Gu, 2022).

## RESULTS

### Microbiome diversity

The sequenced libraries of the V3-V4 marker yielded, for the A and B replicates, 58,581,609 and 55,262,841 raw paired-end reads respectively, with an average of 122,813 and 116,098 reads per sample. After processing from the five mock community samples sequenced for each replicate, our method retrieved 19 bacterial strains to the genus level out of 20 (Fig. S2). Bacteria could thus be detected and identified if their concentration was > 8.8 pg/µL and if their sequence was covered by the SILVA database. The final dataset was composed of 343 samples (192 ME and 151 RF) and 3,574 taxa, of which 21% were shared by both species while 60% were unique to ME, as compared to only 18% for RF. Guano bacterial communities were dominated by Proteobacteria and Firmicutes in both species, followed by Bacteroidota, Actinobacteriota and Desulfobacterota (Fig. 1).

**Figure 1.**
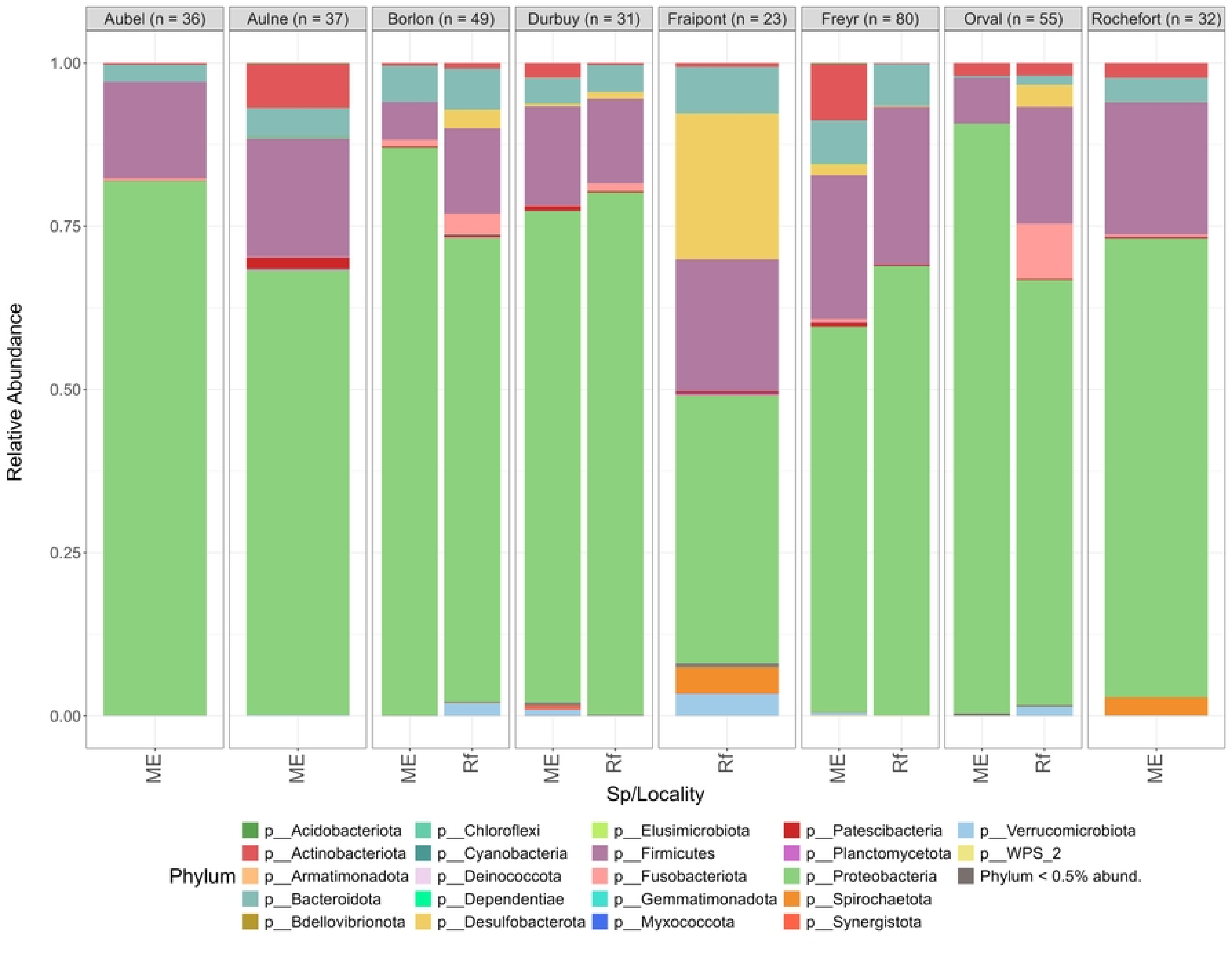

The GLMM constructed for the observed number of ASVs and the Faith’s Phylogenetic Diversity (FPD) index indicated that the ME samples supported a significantly higher microbial diversity than RF, while this difference failed to reach significance according to the Shannon index (Table S2, Fig. 2A).

**Figure 2.**
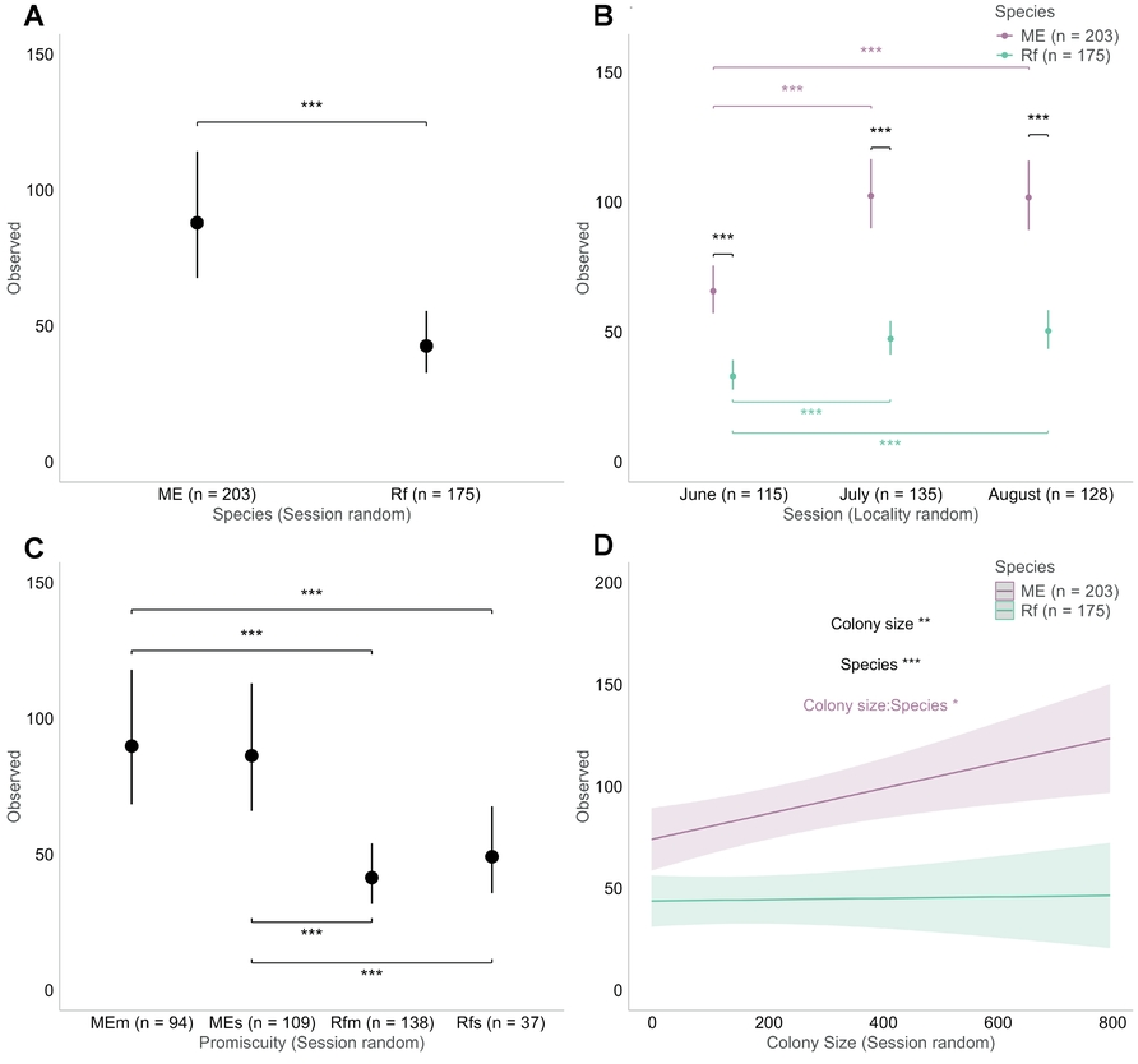

Only the Shannon index differed according to sampling session within each species, while the observed number of ASVs independently varied according to the session and the species (Table S1). FPD was not largely impacted by the session (Table S2). Pairwise comparisons showed that microbial richness was inferior in RF as compared to ME in all sessions (Observed number of ASVs and FPD; Fig. 2B). In addition, pairwise comparisons indicated that the diversity was inferior in June as compared to July and August in RF (Shannon and FPD; Table S2) or in both RF and ME (Observed number of ASVs; Fig. 2B).

The roost composition significantly influenced all alpha-diversity metrics through species identity (Table S1). Pairwise differences revealed that the RFm bacterial diversity was lower than in MEm as inferred by the Shannon index, while it was also lower than in MEs with the FPD. Regarding the observed number of ASVs, all pairwise differences were significant, except the within-species differences, and they indicated that the MEs and MEm colonies supported a higher diversity than the RFs and RFm ones (Fig. 2C).

Finally, model outputs revealed that the colony size did not significantly impact the Shannon index (Table S2), while it held a strong effect on the observed number of ASVs, and this effect differed according to the species, significantly increasing with colony size in ME only (Fig. 2D).

### Microbiome structure

We further aimed to describe how the structure of the RF and ME fecal microbiome was impacted by the species, the sampling month (i.e. the session), the physical proximity (i.e. the roost composition) and the colony size. First, PCoA based on unweighted and weighted UniFrac matrices suggested that locality (i.e. the maternity roost) had little effect on microbial clustering (Fig. S3). Species membership exerted a marked effect on microbial communities, especially on the unweighted UniFrac matrix (Fig. S3). PERMANOVA confirmed significant dissimilarities in microbial community composition according to the species on both distance matrices (Table S2), species being the most discriminating factor overall as it explained 6.6% of the variation on the unweighted UniFrac matrix and 3.5% on the weighted UniFrac matrix. However, PERMDISP revealed significant heterogeneity in dispersion between species on the unweighted UniFrac matrix (F = 5.078, p = 0.028), while this effect was not significant on the weighted matrix.

Roost composition significantly impacted microbiome composition on both UniFrac matrices (Fig. S4), although PERMDISP indicated heterogeneous within-group dispersions (Table S2). The strongest contrasts involved comparisons between host species (RFs-MEs: R² = 9.0%, RFs–MEm: R² = 8.6%, RFm–MEs: R² = 7.9%), whereas the difference between single- and mixed-species colonies within ME remained limited (MEs-MEm: R² = 2.0%; Table S2).

Colony size significantly impacted microbial community structure on the unweighted UniFrac matrix (R² = 0.6%, F = 2.358, p < 0.001), whereas no significant effect was detected on the weighted matrix (p = 0.636). Thus, although statistically significant, the contribution of colony size to microbiome differentiation remained very low overall.

Seasonality also impacted microbial communities, but differently according to the species. In ME, the June samples were partly isolated from those of July and August, which clustered more closely together (Fig. 3A), whereas in RF, the July samples were those standing out the most (Fig. 3B). This visual pattern was supported by PERMANOVA, which revealed significant effects of session on both UniFrac matrices, as well as a significant interaction between species and session (Table S2). In ME, the strongest differentiation occurred between June and July (R² = 8.1%), followed by June and August (R² = 6.6%), whereas July and August were much less distinct (R² = 1.4%). In RF, June and July were also the most differentiated (R² = 9.9%), while the weakest difference was observed between June and August (R² = 4.7%), with July and August remaining intermediate (R² = 6.0%). PERMDISP indicated no significant differences in dispersion between sessions in ME on the unweighted UniFrac matrix, whereas in RF the overall test was significant (F = 3.428, p = 0.034), with pairwise contrasts showing that this heterogeneity was driven by the July versus August comparison only (p = 0.026). On the weighted UniFrac matrix, the opposite pattern emerged, as dispersion differed significantly between sessions in ME (F = 13.765, p < 0.001), notably between June and both July and August, but not in RF.

**Figure 3.**
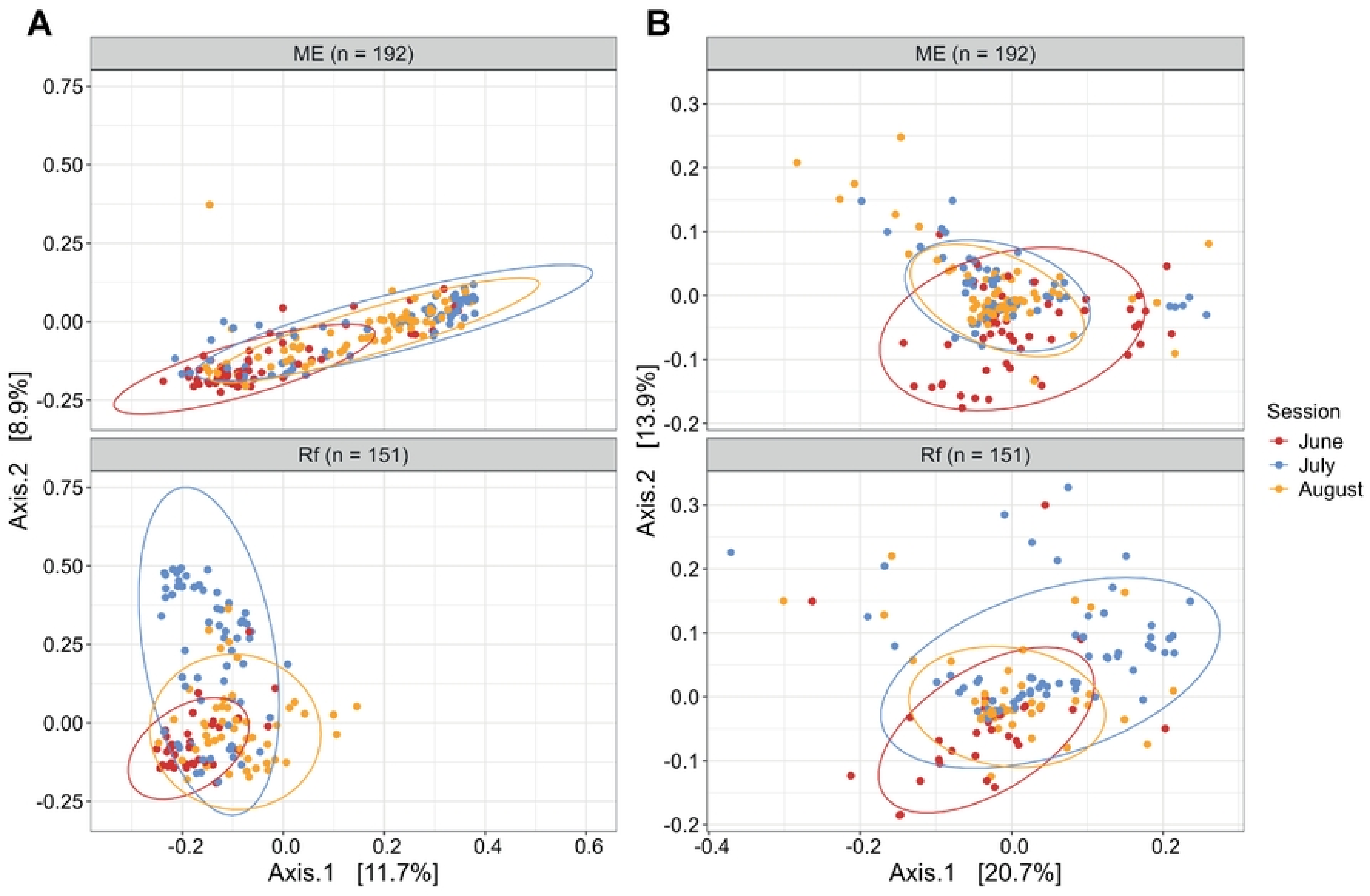

The quality of prediction performance of sample group membership with supervised learning classifiers differed according to the tested variable. Bat host species were well predicted, with an overall accuracy of 94.7% between sample true label and predicted label. Session prediction was not as precise, with an overall accuracy of 78.8%. Most misassignments occurred in July and August, for a final score of correct attribution of 80.5% and 68.4%, respectively. On the contrary, 88.2% of June samples were correctly assigned. Roost composition obtained an overall accuracy of 75.2%, with most misassignments occurring within each species. For instance, 32.1% of the MEm samples were mislabeled as MEs, compared to only 14.3% as RFm and 0% as RFs. Only a single RF sample was wrongly assigned to ME.

### Diet-microbiome relation

We identified 509 prey taxa for ME diet, predominated by Diptera, Araneae and Lepidoptera. The visualizations indicated that richness diversity of prey taxa was higher in June as compared to both July and August for ME (Fig. 4A), and these differences were significant as the confidence intervals (95%) just partly overlapped between the latter two. GLMMs revealed that the prey richness at the order level was at least twofold higher in June as compared to July and August for Araneae, Lepidoptera, Coleoptera, Hymenoptera and Hemiptera, and these differences were significant (Table S2), these trends being reflected in the wPO index (Fig. 4C). We observed a similar pattern for RF diet: despite a lower total number of prey taxa (n = 305), richness diversity was higher in June than other months (Fig. 4B). GLMMs revealed that the prey richness at the order level was at least twofold higher in June as compared to July for Diptera and Hymenoptera but also as compared to August for Diptera (Fig. 4D, Table S2), these trends being also reflected in the wPO index (Fig. 4D). For Hemiptera, the opposite was observed, as the models indicated that the prey richness at the order level was higher in August relative to June and July (Fig. 4D, Table S2). For Lepidoptera, Coleoptera and Araneae, no significant differences appeared. Based on visualization (Fig. 4 A&B), we observed greater prey taxa richness in ME compared to RF regardless of sampling session. For ME, sampling session significantly structured diet composition at the species level (PERMANOVA: df = 2, R² = 0.102, F = 10.911, p < 0.001, from (Vescera et al., 2024)), with all pairwise session comparisons being significant, and it explained more variation than locality (R² = 0.036).

**Figure 4.**
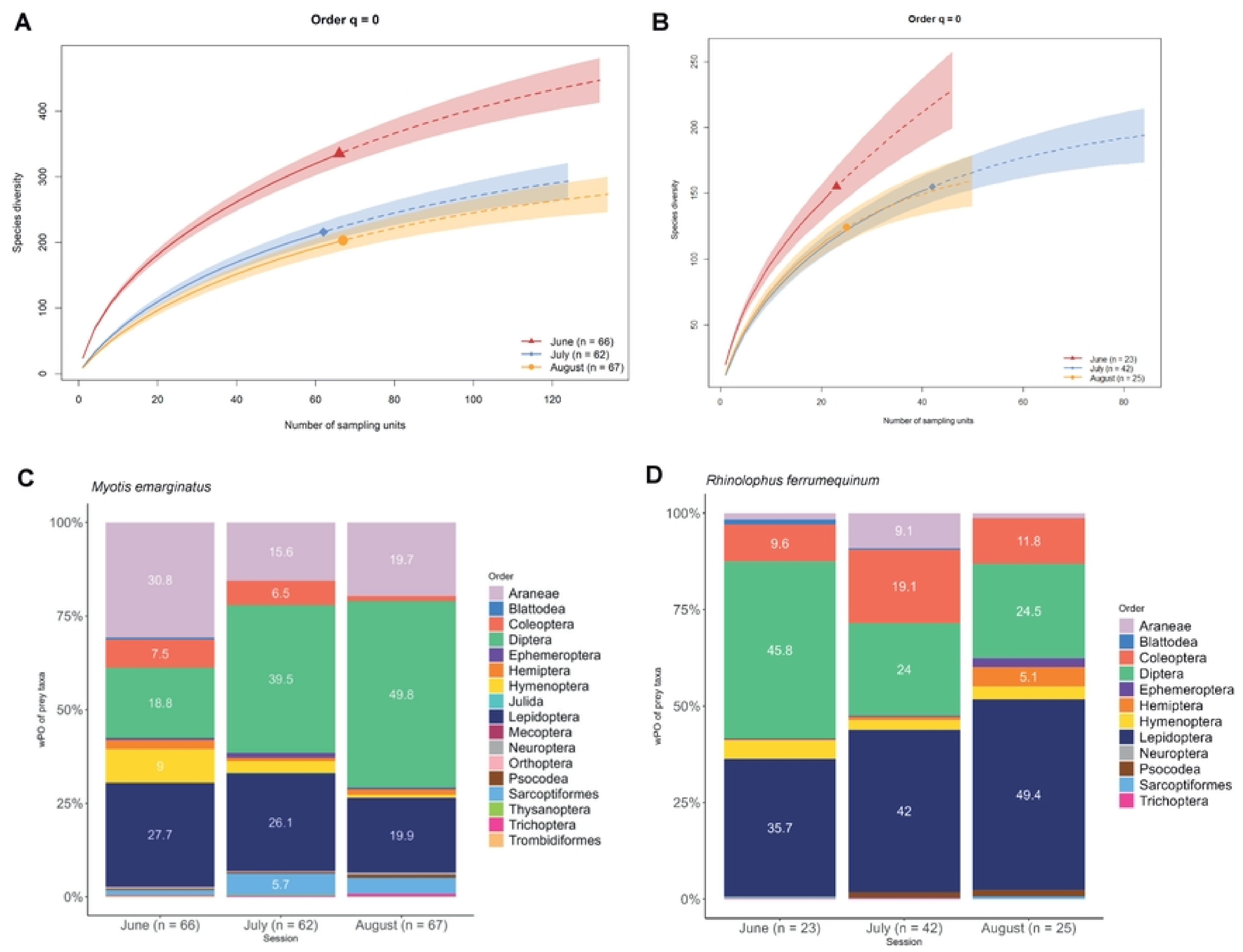

This session effect at the species level was not driven by differences in within-group dispersion (PERMDISP: df = 2, F = 0.446, p = 0.634), supporting a true compositional shift across sessions. At the order level, session differences were even stronger (PERMANOVA: df = 2, R² = 0.202, F = 24.355, p < 0.001), although significant dispersion differences (PERMDISP: df = 2, F = 26.895, p < 0.001) indicate that part of this effect may reflect unequal within-session variability, especially for July and August compared to June (Vescera et al., 2024).

For RF, sampling session also significantly affected diet composition at the species level (PERMANOVA: df = 2, R² = 0.109, F = 5.341, p < 0.001, Fig. S5A). All pairwise comparisons were significant and stronger differences occurred between June and both July and August than between July and August (Table S2). Session explained more variation than locality at the species level (R² = 0.109 vs 0.070), although significant dispersion differences (PERMDISP: df = 2, F = 26.927, p < 0.001) indicate that part of this effect may reflect unequal within-session variability, especially in July and August (Fig. S5b). At the order level, session differences also remained significant (PERMANOVA: df = 2, R² = 0.136, F = 6.853, p < 0.001, Table S2), again mainly separating June from July and August, but significant PERMDISP results (df = 2, F = 7.904, p < 0.001) suggest dispersion also contributed to these patterns.

We finally aimed to examine the influence of host diet on microbial community composition. Across the 183 retained ME samples, the Procrustes rotations between the diet and the microbiome compositional matrices outlined that highest correlations were achieved when both diet and microbiome matrices were summarized at fine taxonomic ranks (ASV and species; Fig. S6a, Table S3). All pairwise rotations reached the maximum significance level given the number of permutations (p = 0.001 for 999 permutations).

In ME, the sjSDM-based heatmap was thus built on a microbial matrix summarized at the ASV taxonomic level (Fig. 5A). A whole range of bacterial ASVs were positively or negatively associated with dietary items (Fig. 5A). Among the Bacteroidota phylum, the *Apibacter* genus was connected to a guano sample containing one of the following diet items: the Araneae *Araneus angulatus*, the Diptera *Musca domestica* and *Limonia nubeculosa* or the Lepidoptera *Laothoe populi* (Fig. 5A). These arthropods were more frequently detected in July and August relative to June in the ME diet (Vescera et al., 2024). Among the Firmicutes phylum, the *Spiroplasma* genus was related to the presence of the Diptera *Tipula*, the Araneae *Zilla diodia* or the Coleoptera *Denticollis linearis* in guano samples (Fig. 5A). These arthropods were mostly identified in June in the ME diet (Vescera et al., 2024). Among the Proteobacteria phylum, the *Morganella* and *Proteus* genus were both more strongly associated with arthropods predominantly detected in July and August (the Diptera *Scathophaga stercoraria*, *Musca domestica* and *Stomoxys calcitrans* (Vescera et al., 2024; Fig. 5A). Inversely, the *Methylorubrum* bacterial genus was related to arthropod taxa being mostly consumed in June (the spiders *Zilla diodia* and *Gibbaranea gibbosa*; Vescera et al., 2024; Fig. 5A). On the contrary, some bacteria did not associate negatively (or only barely) with any arthropod taxa and were instead positively related to all diet taxa to some degree. That is the case of the *Enterococcus, Clostridium sensu stricto* and *Romboutsia* genera from the Firmicutes phylum and the *Enterobacteriaceae, Escherichia Shigella, Hafnia Obesumbacterium* and *Pseudomonas* taxa from the Proteobacteria phylum (Fig. 5A).

**Figure 5.**
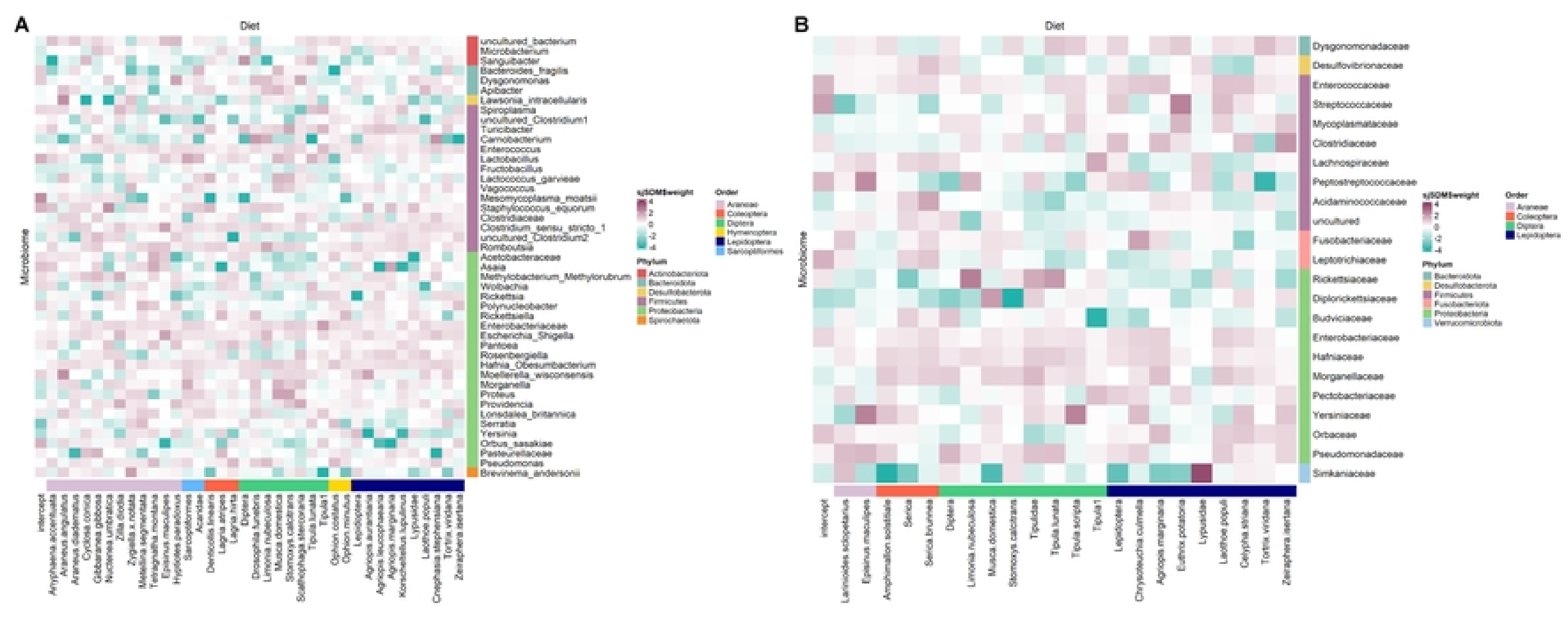

In regard to the diet-microbiome link for the 81 retained RF samples, the Procrustes rotations between the compositional matrices outlined that highest correlations were also achieved when diet was summarized at fine (ASV) taxonomic ranks but, contrary to ME, for the microbiome considered at a broad level (family; Fig. S6b, Table S3). All pairwise rotations reached the maximum significance level given the number of permutations (p = 0.001 for 999 permutations), except at the order level of the diet matrix, for each one of the microbiome levels (Table S3).

In RF, the sjSDM-based heatmap was thus built on a microbial matrix summarized at the family taxonomic level (Fig. 5B). The Desulfovibrionaceae (from the Bacteroidota phylum) and *Acidaminococcaceae* (from the Firmicutes phylum) microbial families were connected to a gut containing Coleoptera and particularly *Serica brunnea* (Fig. 5B), which was detected almost exclusively in the July samples in the RF diet (Table S4). Conversely, the Desulfovibrionaceae detection was lowered in the presence of the Lepidoptera *Celypha striana* in the RF gut (Fig. 5B). This insect was mostly consumed in July and August. Among the Proteobacteria phylum, the Pseudomonadaceae family was more strongly associated with arthropods predominantly detected in July (the spider *Episicus maculipes* and the Diptera *Tipulidae and Tipula lunata ;* Fig. 5B).

## DISCUSSION

We aimed to determine which ecological, behavioral and reproductive factors drove the microbial diversity, structure and composition of two temperate insectivorous bats, i.e. *Myotis emarginatus* and *Rhinolophus ferrumequinum*. More specifically, we explored the influence of species identity, temporal variation throughout the breeding season, roost composition, colony size and diet on the fecal bacterial communities of these two phylogenetically distant bat species. Overall, our findings indicate that the microbiome was mainly shaped by host species and seasonality, whereas physical proximity within shared maternity colonies and colony size played a much weaker role. We further revealed that diet and microbiome were most strongly connected at fine taxonomic levels, especially in ME, suggesting that subtle seasonal shifts in prey use may be mirrored by equally subtle changes in bacterial community composition. Taken together, these results support the view that microbial community assembly in free-ranging bats is primarily influenced by host-specific ecological filtering and by short-term seasonal dynamics related to food turnover, rather than by co-occurrence in the same roost alone. However, fully disentangling reproduction-related effects (gestation, parturition, lactation, presence of juveniles) from diet-driven shifts remained difficult. Nevertheless, colony counts indicate that birth timing differed between species and matched their distinct seasonal microbiome patterns.

### The microbiome is species-specific

The strongest signal emerging from this study is the marked structuring of the microbiome according to host species, hence supporting our first hypothesis. Similar to an array of previous studies on bat microbiota worldwide (Gerbáčová et al., 2020; Corduneanu et al., 2023; Xiao Y. et al., 2019; Ingala et al., 2021; Lutz et al., 2019; Luo et al. 2026), we showed that host identity was the clearest predictor of bacterial community composition, and that this effect extended to alpha-diversity patterns as well. This result is particularly noteworthy since both focal species are insectivorous, occupy the same region during the breeding season and can share maternity colonies. Thus, broad overlap in dietary guild and geographic distribution is not sufficient to erase host-specific microbial signatures.

This host effect likely originates from the combined ecological and physiological differences between the two bats. ME and RF belong to distant phylogenetic lineages and differ in echolocation mode, hunting strategy, habitat use and diet spectrum (Arthur & Lemaire, 2021; Alberdi et al., 2020; Galan et al., 2018; Hao et al., 2024). Such ecological differences are likely translated into distinct digestive environments, distinct exposure to prey-associated and environmental bacteria, and distinct selective pressures acting on the gut microbiome. In that respect, our results agree with the suggestion of Lutz et al. that the effect of phylogeny on the microbiome may partly reflect congruence in host ecology rather than evolutionary history alone (Lutz et al., 2019). A recent study on two communally roosting North American species likewise found that gut microbiomes remained clearly distinct between host species despite broad ecological overlap, while roost identity additionally explained a smaller part of the variation within one host species (Lebeuf-Taylor et al., 2025). Similarly, a multispecies study on insectivorous bats from southern China highlighted host species as a major determinant of microbiome structure, together with geography and diet composition (Dai et al., 2024). Our findings, consistent with previous studies, suggest that host identity remains one of the strongest predictors of microbiome composition in bats, even when species share broad ecological similarities.

Alongside this interspecific structuration, our results also revealed substantial variability among samples within each host species. Such inter-sample heterogeneity is common in bat microbiome studies (Banskar et al., 2016; Dietrich et al., 2017; Ingala et al., 2021; Presley et al., 2021) and may arise from fine-scale variation in recent diet, reproductive state, physiology or microhabitat use. Because our samples consisted of non-invasively collected guano, we could not ensure that each fecal pellet originated from a distinct bat individual, and the observed variability may thus include both within- and between-individual components. Nevertheless, this high variability is biologically meaningful. It supports the idea that the bat fecal microbiome is a dynamic system, potentially characterized by large taxonomic turnover even when some underlying ecological functions remain conserved, as proposed under the framework of functional redundancy (Ingala et al., 2021).

Interestingly, ME exhibited higher alpha-diversity than RF for the observed number of ASVs and Faith’s PD. This may appear counterintuitive because RF is the larger-bodied species (Arthur & Lemaire, 2021; Kervyn et al., 2022), and body size has sometimes been linked positively to gut microbiome alpha-diversity at broad comparative scales (Reese & Dunn, 2018). However, such relationships are weak and context-dependent, and they are strongly modulated by gut physiology, trophic niche and host ecology rather than by body size alone (Reese & Dunn, 2018). In bats, recent evidence further suggests that body size is often outweighed by other variables, and a 2026 study even found no significant effect of body size on gut microbiota compared with diet and environmental variation (Huang et al., 2026). In the present case, the higher alpha-diversity of ME is therefore more plausibly explained by its broader prey spectrum, stronger seasonal diet reorganization and possibly greater intake of transient prey-associated bacteria than by body size differences per se.

### Roosting conditions do not induce broad microbiome homogenization

We had secondly hypothesized that physical proximity in mixed-species maternity colonies could facilitate bacterial transfer between the two hosts and thereby promote some level of microbiome convergence. This prediction was not supported. Although roost composition explained part of the observed variation, its contribution remained limited relative to the effect of host species, and mixed colonies did not erase the distinction between ME and RF. Consequently, close spatial association between species does not appear sufficient to override host filtering at the level of whole guano bacterial communities Thus, our second hypothesis received only weak support. However, single-species RF roosts were represented by a single colony (Fraipont, 23 samples), so the RFs-RFm comparison cannot separate roost composition from the characteristics of that one colony.

Previous studies had raised the possibility that close contact in bats may facilitate microbial exchange (Corduneanu et al., 2023; Dietrich et al., 2018; Xiao Y. et al., 2019), especially under conditions of captivity or high-density aggregation. However, broad bacterial homogenization should not be expected from contact alone. Even if some bacteria are transferred between hosts, their persistence in the gut likely depends upon compatibility with the host intestinal environment, immune status and diet. The maintenance of clear species-specific signatures in our mixed colonies therefore suggests that such filters remain strong. Our data do not argue against occasional bacterial exchange, but rather indicate that co-roosting is insufficient to reshape the overall microbiome structure of these two hosts. Further investigation of the fur microbiome could be more informative in that regard.

Contrary to our fourth hypothesis, colony size had little influence on the guano microbiome. It explained only a small part of the variation in community structure, and its only clear effect was a moderate increase in observed richness in ME. Importantly, the higher colony sizes in ME colonies did not explain the higher richness of ME. ME from small mixed colonies were as rich as those from large single-species colonies, and ME remained richer than RF across the whole range of colony sizes, even when roost identity was accounted for. This richness gap therefore appears to be a host-specific trait, probably linked to the broader diet of ME, rather than an effect of colony size.

### Seasonality and reproduction reshape microbiome communities

Temporal variation was the second key driver of microbiome variation, which supports our third hypothesis. Importantly, the three sampling sessions were not arbitrary monthly categories, but corresponded to biologically distinct phases of the breeding season, including pregnancy, parturition, lactation and early post-lactation. In bats, these reproductive stages are associated with pronounced changes in energetic expenditure, behavior, social interactions, stress levels and immune investment (Kurta et al., 1989; Phillips et al., 2012; Klose et al., 2006; Christe et al., 2000; Dietrich et al., 2015; Drexler et al., 2011; Altizer et al., 2006; Hoarau et al., 2023). Seasonal restructuring of the microbiome is therefore likely to integrate both physiological changes in the host and temporal variation in prey communities (Dietrich et al., 2018; Gu et al., 2024; Xiao G. et al., 2019).

In ME, the microbiome followed a particularly consistent June versus July-August pattern. This is biologically coherent with the seasonal dietary shift previously described in this species, whereby females move from a diverse and spider-rich spring diet toward heavier exploitation of Diptera, especially cattle-associated flies, during the highly energy-demanding period of parturition and lactation (Vescera et al., 2024). In ME, this dietary shift also coincided with parturition, as newborn pups were present in most colonies from the July session onwards.

Diet and reproductive state therefore shifted together in this species and could not be fully decoupled. The parallelism between diet and microbiome suggests that bacterial communities are not merely responding to season itself, but to a combination of reproductive condition and dietary reorganization. Such a pattern aligns well with the broader idea that microbiomes may contribute to host adjustment during costly life stages by helping process profitable foods, optimize nutrient extraction or buffer rapid shifts in diet composition (Ingala et al., 2021; Gu et al., 2024; Phillips et al., 2012). One unexpected result of this study is an apparent decoupling between diet richness and microbiome richness in June; we examine this pattern together with the diet-microbiome relationship below.

This offset fits the distinct seasonal patterns of the two species. In each species, the strongest compositional break occurred around the session when births began: between June and July in ME, and in July in RF. Data dispersion followed the same timing. It was highest in June in ME and in July in RF, so it peaked in each species during late pregnancy and the onset of parturition, and decreased once lactation was established. At that stage, colonies contain females at different reproductive stages (pregnant, parturient or newly lactating), which differ in hormonal state, immunity and energy needs (Kurta et al., 1989; Dietrich et al., 2018; Phillips et al., 2012; Gaona et al., 2019). Once most females are lactating, their physiology and diet may converge, which would explain the more homogeneous samples later in the season. In RF, the August samples were again closer to June ones, which supports a transient shift around parturition rather than a progressive change.

In contrast, the presence of juveniles did not increase microbiome variability. Pellets from juveniles were collected in the boxes in August, probably when the oldest RF pups were about four weeks old and ME juveniles had started flying (Arthur & Lemaire, 2021). Yet dispersion was lower in August than earlier in both species. This agrees with studies of temperate insectivorous bats that found no age effect on the fecal microbiome (Vengust et al., 2018; Hughes et al., 2018; Huang et al., 2026). However, we could not assign pellets to adults or juveniles, so a small contribution of juveniles cannot be excluded.

Altogether, both species experienced seasonal microbiome restructuring, but at different times, which followed their different birth timing. In each species, compositional change and dispersion peaked around late pregnancy and parturition: between June and July in ME, where this coincided with a major dietary shift, and in July in RF. Microbiomes then became more homogeneous during lactation.

### Diet and microbiome are connected across broad seasonal patterns and at fine taxonomic scales

Our results support the hypothesis of a tight diet-microbiome interconnection, but also indicate that this relationship operates at several levels. First, the broad patterns in alpha-diversity already suggest that the microbiome is linked to host feeding ecology. Indeed, ME exhibited a higher prey richness than RF, and the same interspecific pattern was observed for microbiome alpha-diversity. This concordance is consistent with the idea that a broader and more heterogeneous diet may expose hosts to a wider range of food-associated bacteria and may also require a more diverse digestive community (Schmiedová et al., 2022; Ingala et al., 2021; Gu et al., 2024). However, this relationship is not purely linear, as microbiome richness did not simply track prey richness through time.

Both species displayed their highest prey richness in June, whereas microbiome richness was lower in June than later in the season. This decoupling suggests that bacterial diversity is not a passive mirror of the number of prey taxa consumed. Rather, microbiome dynamics could to be more strongly influenced by prey identity, prey nutritional value and host physiological state than by dietary breadth alone. Similar conclusions have been drawn in other vertebrates, in which food composition proved more important than diet diversity per se in structuring gut microbial communities (Schmiedová et al., 2022; Teng et al., 2022; Holmes et al., 2019; Li et al., 2016). In the present study, June may correspond to a period during which bats exploit a wider prey spectrum, while the gut environment is still shaped by the physiological constraints of late pregnancy and early reproductive transitions. Conversely, the lower dietary richness but higher microbial richness observed later in the season may reflect a gut environment more favorable to bacterial diversification during lactation and early post-lactation, when energetic demands are at their peak (Kurta et al., 1989; Phillips et al., 2012).

This broad decoupling was particularly clear in ME, where the microbiome mirrored the seasonal diet transition described above (Vescera et al., 2024), with bacterial community structure closely tied to dietary reorganization throughout the breeding season.

In RF, the diet-microbiome relationship also appeared significant, but more complex. Sampling session significantly structured diet composition, yet part of this dietary pattern was associated with greater dispersion in July and August than in June. A comparable signal was detected in the microbiome, where July samples stood out compositionally, and dispersion also differed significantly, especially between July and August. This convergence between diet and microbiome dispersion is consistent with the joint effects of dietary change and heterogeneous reproductive states among females around parturition, rather than a simple directional shift in composition.

Beyond these broad temporal patterns, the Procrustes analyses showed that the strongest concordance between the two datasets was obtained when both diet and microbiome were considered at fine taxonomic resolution in ME. This is an important result because most previous bat studies have focused on broad dietary guilds rather than on detailed prey composition (Corduneanu et al., 2023; Ingala et al., 2021; Popov et al., 2023; Presley et al., 2021; Gu et al., 2024; Iyer et al. 2025). Here, we show that even within a single trophic guild, fine-scale variation in prey identity is linked to fine-scale variation in bacterial composition.

In ME, some of the bacterial taxa most strongly associated with particular diet items were also linked to prey varying temporally, supporting the interpretation that at least part of the bacterial signal may reflect recent ingestion of prey-associated microbes (Gu et al., 2024; Wu et al., 2011; Voreades et al., 2014; Fleischer et al., 2024). At the same time, several bacterial genera were positively associated with a wide range of prey taxa, which rather suggests that they represent stable commensal taxa in the gut. The guano microbiome of these bats may therefore combine a relatively persistent host-associated component with a more transient fraction reflecting recent diet and prey-borne bacterial inputs.

In RF, the Procrustes analyses revealed that the strongest diet-microbiome concordance was obtained when the diet was kept at a fine resolution, but the microbiome was summarized at the family level. This may reflect a coarser type of dietary filtering, whereby different prey taxa promote similar bacterial groups, or greater functional redundancy among bacterial lineages. Accordingly, the diet-microbiome link appears to exist in both bat species, but in a more fine-tuned manner in ME than in RF.

### Study limitations

Several limitations should be considered when interpreting our results. First, because bacterial communities were characterized from guano, it remains difficult to disentangle resident gut bacteria from transient microorganisms introduced through prey or from the surrounding environment. This issue is especially relevant in insectivorous bats, whose short digestive transit and low gut retention times may increase the contribution of recently ingested bacteria to fecal profiles (Gu et al., 2024; Price et al., 2015; Klite, 1965; Jones et al., 2022). Second, the associations described here between diet and microbiome remain correlative. Third, sample sizes were uneven among roost composition categories. In particular, single-species RF roosts were represented by a single colony, which limits the power and generality of the co-roosting comparison in RF. Fourth, colonies were classified as single or mixed based on long-term annual monitoring, which suggests that their species composition is stable over time (C.V., Q.S., personal observation), but we cannot ensure that single-roosts never temporarily hosted a few individuals of the other species. Fifth, the July session spanned three weeks (29 June–20 July), so colonies were sampled at slightly different reproductive stages within the same session. In addition, as ME pups could not be counted, so juvenile presence was not included as a variable in our models. Finally, our study covered only one breeding season, and the temporal patterns described here should therefore not yet be generalized as full interannual dynamics.

## Conclusion

Overall, we showed that host species identity and temporal variation throughout the breeding season were the main drivers of bacterial community variation, whereas roost composition and colony size contributed much less to the observed patterns. In addition, our results revealed a significant link between diet and microbiome, especially in *M. emarginatus*, in which the strongest associations were detected at fine taxonomic levels, indicating that subtle shifts in prey composition may be accompanied by equally subtle restructuring of bacterial communities. In both species, seasonal microbiome variation likely reflected a combination of dietary shifts and reproductive changes, and its timing followed the onset of births, which occurred earlier in *M. emarginatus* than in *R. ferrumequinum*. Importantly, the persistence of species-specific microbial signatures even in mixed maternity colonies indicates that physical proximity does not override host-associated filtering. More generally, our study highlights that the guano microbiome of insectivorous bats reflects a complex interplay between host traits, reproduction and diet, rather than the influence of a single factor, and suggests that such ecological flexibility may be especially important at the northern margin of the species range, where environmental conditions may be less favorable and food opportunities more constrained.

## Acknowledgments

The authors are thankful to the DNF (Département de la Nature et des Forêts) for allowing access to the bat roosts to apply our experimental design. We would also like to warmly thank the private owners of buildings hosting these bat colonies for welcoming us. We are especially grateful for any volunteer who devoted time and energy to the sampling. In particular, this work would not have been possible without the technical and methodological support of the Plecotus division of Natagora. We sincerely thank them for their implication in this project.

## Data availability

The dietary data for *M. emarginatus* were published previously and are available in Vescera et al. (2024; https://doi.org/10.1371/journal.pone.0302028). The dietary data for *R. ferrumequinum* are provided in the Supplementary Material (Table S4). The bacterial 16S rRNA dataset (processed ASV table with taxonomic assignments and sample metadata, in BIOM format) and the R script used for the microbiome analyses are available in the Figshare repository: https://figshare.com/s/3203fe28153077c4fd78

## Funding

This project was supported by the Belgian National Fund for Scientific Research (FNRS; https://www.frs-fnrs.be/fr/) through a doctoral grant awarded to C.V. (FRIA-FNRS FC 36435).

## Conflict of interest disclosure

The authors have declared that no competing interests exist.

## Ethics approval statement

Access to the bat roosts was authorized by the DNF (Département de la Nature et des Forêts) authorities from the SPW (Service Public de Wallonie; permit 2021-RS-10).

## Supporting information captions

**Figure S1.** A) Sampling sites. Location of the eight sampled maternity colonies of *Myotis emarginatus* and *Rhinolophus ferrumequinum* studied for their microbiome in Wallonia, Belgium. B) Number of samples. The number of analyzed samples is highlighted for each species ((a) *Myotis emarginatus*, ME and (b) *Rhinolophus ferrumequinum,* RF), per sampling session, per roosting colony (locality) and according to the mixing status of the colony (i.e. whether this is a single versus mixed species maternity roost). In the legend and on the upper delimitation, n = number of individual fecal pellets.

**Figure S2.** Positive control output. Abundance plots of the bacterial taxa retrieved in the mock community, which served as positive control and was sequenced on each PCR plate for each of the duplicate (a and b) along the guano samples. Note that the colors from each replicate do not match. We used a mock community (HM-783D: BEI Resources, U.S.) composed of genomic DNA from 20 bacterial strains at known concentrations.

**Figure S3.** PCoA of the locality per species. Principal-coordinate analysis, based on the unweighted (a) and weighted (b) UniFrac distance matrices of the microbiome from guano samples. Colors indicate the sampling location of the droppings in Wallonia, Belgium (i.e. the maternity roost). Shape symbols represent the species: ME (*Myotis emarginatus*) or RF (*Rhinolophus ferrumequinum*). n = number of individual fecal pellets.

**Figure S4.** PCoA of the roost composition per species and per session. Principal-coordinate analysis, based on the unweighted (a) and weighted (b) UniFrac distance matrices of the microbiome from guano samples. Shape symbols represent the species: ME (*Myotis emarginatus*) or RF (*Rhinolophus ferrumequinum*). Colors represent the roost composition of the maternity colony (“m” stands for mixed colony and “s” stands for single colony). n = number of individual fecal pellets.

**Figure S5.** (A) NMDS visual output for RF diet. Non-Metric Multidimensional Scaling, based on a Horn-Morisita dissimilarity matrix constructed on the weighted percentage of occurrence data of the diet (wPO: within each sample, it is the prey item occurrence/total number of occurrences of all prey*100). Colors indicate the sampling session: June, July and August. Shape symbols represent the sampling location of the *Rhinolophus ferrumequinum* droppings in Wallonia, Belgium: Durbuy, Freyr and Orval. In the legend, n = number of individual fecal pellets. (B) Box plot of distance to centroid for each sample based on Horn-Morisita dissimilarity matrix for RF diet according to sampling session.

**Figure S6.** Strength of the link between the diet and the compositional microbiome. Correlation outputs of the Procrustes rotations ran between the diet and the compositional microbiome ordinations, each summarized at several taxonomic levels, for (a) *Myotis emarginatus* and (b) *Rhinolophus ferrumequinum.* Only significant correlations are showed (p-value ⩽ 0.05).

**Table S1.** List of information for each sample collected.

**Table S2.** Details of GLMM outputs, contrasts, PERMANOVA and PERMDIST for microbiota analysis and bat diet.

**Table S3.** Procrustes analysis outputs for ME and RF between microbiota and diet composition.

**Table S4.** Occurrences of the prey identified in the diet of *Rhinolophus ferrumequinum*. Num: number; TO: Taxa Occurrences; FTO: Frequency of Taxa Occurrences.

## Notes

### Competing Interest Statement

The authors have declared no competing interest.

